# Exploring neutrophil extracellular vesicles and astrocyte morphology in the CVN Mouse Model

**DOI:** 10.64898/2026.11.29.770082

**Authors:** Eelynna Weng, Clara Woods, Aminata P. Coulibaly

**Affiliations:** Biology Department, West Virginia University, USA; Department of Neuroscience and Rockefeller Neuroscience Institute, West Virginia University, USA

**Keywords:** neutrophils, neutrophil extracellular vesicles, nEVs, Alzheimer’s Disease, AD, amyloid beta

## Abstract

Neuroinflammation is an important contributor to Alzheimer’s Disease (AD) pathology. Although previous studies showed neutrophil recruitment to the AD brain to be critical to disease progression, their interaction with astrocytes in AD is still unclear. In this project, we used the APPSwDI-Nos2-/-(CVN) mouse model of amyloidosis to characterize the interaction and potential effect of neutrophils infiltration on astrocytes in disease progression. Brain characterization of the CVN mouse showed abundant presence of neutrophil particles reminiscent of neutrophil-derived extracellular vesicles (nEVs). nEVs are bioactive vesicles that carry proteins and genetic material, influencing immune and inflammatory responses. Our results show an increased number of nEVs and association with amyloid beta (Aβ) plaques in the AD brain overtime. Previous studies showed nEVs modulate immune activity. Therefore, we hypothesized that nEVs will be associated with reactive astrocyte morphology and increase astrocyte internalization of Aβ with disease progression. Our data showed more nEVs in the CVN brain at 20 months of age when compared to 3 months of age. There was an increase in the number of astrocytes with internalized Aβ, and Aβ+nEVs at 20 months of age. Morphological analysis of astrocytes indicates that astrocytes from 20-month CVN possess more complex branching than astrocytes in 3 months CVN mice. Interestingly, at 20 months of age, astrocytes with nEVs+Aβ have a greater radius than those from 3-months CVN mice. An increase was observed as in astrocytes with nEVs+Aβ over time. In addition, astrocytes with internalized Aβ and/or nEVs show an increase in vimentin expression, suggesting increased reactivity. The results of this study revealed a potential association between nEVs and astrocyte morphology and its internalization of Aβ during AD progression.

## Introduction

Neuroinflammation plays an important role in Alzheimer’s Disease (AD) pathology.^1^ Previous studies showed that neutrophils are recruited into the AD brain early in disease pathology. In humans, neutrophils that circulate in the brain of AD patients can contribute to neuronal and axonal damage.^2^ Neutrophils are part of the peripheral immune system and are the most abundant white blood cell type in human blood.^3^ They are critical to containing pathogens through phagocytosis and antimicrobial properties.^4^ Due to their antimicrobial properties, enzymes released from neutrophils can cause damage to healthy tissues execrating inflammation. Neutrophils are known to infiltrate the brain during AD, leading to increased inflammation, damage to the blood brain barrier, and facilitating the infiltration of other cells into the diseased brain.^5^ For example, neutrophils can stall in the brain capillaries causing focal hypoxic regions due to decreased blood flow, which contributes to cognitive dysfunction.^5^ Our lab and others have shown functional deficit in neutrophils isolated from AD.^6,7^

The importance of extracellular vesicles (EVs) in normal nervous system function is well established.^8^ In the context of AD, neuron derived EVs in the peripheral are being analyzed as potential biomarkers of disease progression.^8^ In addition, EVs were found localized near Aβ plaques in various AD mouse models.^9^ In the immune system, EVs are released during basal conditions, and used to dampen or amplify inflammation.^10,11^ Neutrophil-derived EVs (nEVs) facilitate cell-cell contact and mediate pro- and anti-inflammatory effects.^12^ nEVs have been shown to alter the morphology, the phagocytic activity and expression of surface molecules, cytokine release, and induce cell proliferation of other immune cells.^13^ Pro-inflammatory functions of nEVs include increased reactive oxygen species (ROS) production and increased cytokine secretion; while anti-inflammatory functions include suppression of cytokine production and phagocytosis.^14^ Though the infiltration of neutrophils in the AD brain has been documented, nEVs are yet to be characterized and documented.

Here, using the APPSwDl-Nos2^-/-^ (CVN) mouse model of amyloidosis, we characterized the presence of nEVs in young (3 months) and aged (20 months) mice.^14^ In the CVN mouse, amyloid beta (Aβ) plaque accumulation begins around 3 months of age, and significant cell loss, and behavioral changes are observed around 6 months of age.^15^ By 13 months, the CVN model begins showing signs of severe neurodegeneration including severe neuronal loss, Aβ accumulation, abnormal behaviors, and hippocampal cell loss.^15^ The role of EVs in this mouse model, and amyloidosis in general, are currently unclear.

The goal of this project was to characterize nEVs in the CVN brain over disease progression. Because nEVs modulate immune activity, we also characterized changes in astrocyte function in proximity to nEVs in the CVN brain. We hypothesized that nEVs will be associated with reactive astrocyte morphology and increase astrocyte internalization of Aβ with disease progression. The morphology of reactive astrocytes is characterized by the hypertrophy of their processes and soma, and retraction of several processes.^16^ Our results show nEVs in multiple brain regions of the brain. The number of nEVs in the brain increased with age. The number of nEVs associated with Aβ increased with age in the CVN mouse. Astrocytes were observed internalizing nEVs and/or Aβ, with the number of astrocytes with these proteins increasing with age.

Morphological characterization of astrocytes in the CVN mouse showed an overall decrease in complexity (radius, branching, ramification index, and process density) when compared to astrocytes from WT mice. In addition, though the expression of reactivity markers, like vimentin, increases in astrocytes with internalized proteins, their complexity increased significantly in the brain with age. These results suggest that interaction with nEVs may alter astrocyte function during disease progression.

## Material and Methods

### Animals

3- and 20-month-old CVN (APPSwDI-Nos2-/-) mice of both sexes were used in all experiments. Aged matched B6129SF2/J (3xTg-WT) and FVB/NJ mouse strains were used for control. Mice were kept on a 12:12-hour light cycle at room temperature (22-25°C). Food and water were provided *ad libitum*. All experiments were done with the approval of the West Virginia University Animal Care Use Committee.

### Immunohistochemistry (IHC) protocol

Following transcranial perfusion with 1x PBS and 4% paraformaldehyde, brains were collected and post-fixed for 1 week (Fig 1). Brains were sagitally sectioned on the vibratome, and sections corresponding to plate 15 of the Allen Brain Sagittal Atlas were processed for IHC. Free floating sections were rinsed with 1x PBS, blocked in blocking buffer for 1 hour (0.1% Triton-X, 5% NGS), and incubated in primary antibodies (anti-Ly6B, anti-GFAP, anti-CD31, anti-Aβ, anti-Vimentin: ThermoFisher, Waltham, MA, US; 1:500) overnight at 4°C. Brain sections were rinsed and incubated in secondary antibodies for 2 hours at room temperature and mounted with 100 µL FluoroMount G (ThermoFisher, Waltham, MA, US; 1:500). Four brain regions, orbitofrontal cortex, hippocampal CA3, subiculum, and thalamus, were imaged on a Nikon AIR/SIM confocal microscope.

**Figure 1.**
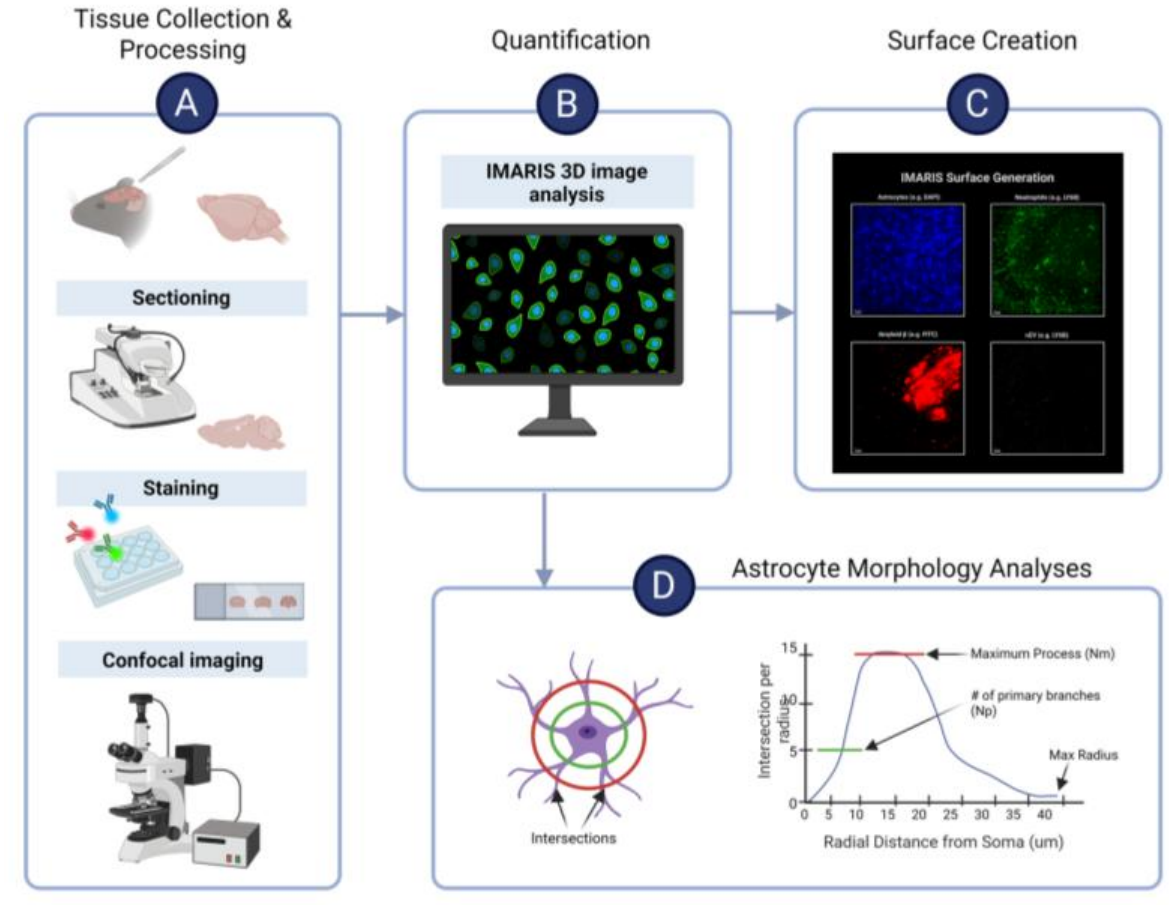
Diagrammatic representation of the methodology used in this study. **A.** 3 and 20 male and female CVN brains were collected after perfusion, sagitally sectioned, sections stained and imaged using a Nikon AIR/SIM confocal microscope. **B**. Absolute intensity thresholds were used to generate 3D images on IMARIS for analysis. **C**. Surfaces were created from the 3D renditions for GFAP (astrocytes), Aβ, LY6B (neutrophils, and nEVs). **D**. Sholl analysis was performed using filament creation. The radius and number of Sholl intersections were used to determine the Schoenen ramification index (SRI), sum of intersections, max radius, and the “bushiness” of astrocytes

### IMARIS quantification

Confocal z-stacks of the brain were quantified using the IMARIS software. Z-stacks were imported into IMARIS and rendered into 3D volumetric images. For each confocal image, absolute intensity thresholds were adjusted using values obtained from no primary and wild-type controls, to isolate true signals. Surfaces were created using the “surface” tool for all markers: Ly6B (neutrophils and nEVs), Aβ, GFAP and vimentin (astrocytes). LY6B surfaces were binned by volume: nEVs (3 µm^3^ or smaller) and neutrophils (200 µm^3^ or larger).^17^ Total number of surfaces were obtained from the “statistics” tab. For cell-to-cell interactions and colocalization, the relevant surface was selected and filtered by shortest distance to surface. Distances between nEVs and astrocytes were set to 0 to -0.5 um (phagocytosed/internalized).

### Sholl and Schoenen Ramification index analysis

Astrocytes in each image were separated into 4 categories: astrocytes (with no detectable internalized protein), astrocytes with internalized Aβ, astrocytes with internalized nEVs, and astrocytes with both internalized Aβ and nEVs. Sholl analysis was performed on each cell type. The radius and number of intersections were exported from the statistics tab. Astrocytic morphological characteristics were determined from the information obtained in the Sholl analysis, including Schoenen ramification index (SRI), the sum of intersections, the max radius, and the branch density or “bushiness”, as previously described.^18,19^ These analyses were done in the CA3 region of the hippocampus.

### Statistical Analysis

All data were statistically analyzed using GraphPad Prism 11 software (GraphPad, La Jolla, CA, US). Welch’s 2-tailed unpaired t-tests were used to compare variables between 3 and 20 months of age, including Aβ, changes in astrocytes, nEVs. Where appropriate, a one-way or two-way ANOVA was used to assess changes across multiple astrocyte subtypes and time (including control).

## Results

### Most neutrophil signals in the CVN brain are from nEV like particles

The CVN brains showed a marked absence of intact neutrophils (Suppl. Fig. 1A), with most Ly6B+ particles with volumes between 0-3 µm^3^ (Suppl. Fig. 1A), while the cellular volume of a mouse neutrophil is approximately 200 µm^3^.^20, 21^ Previous studies have characterized neutrophil extracellular vesicles (nEVs) to be between 10-1000 nm in diameter (below 1um^3^ volume) and are reminiscent of the Ly6B+ particles observed in the CVN brain.^22^

### nEVs and large Aβ plaques increase over time

In the CVN brain, the overall number of Aβ plaques remained constant from 3 and 20 months of age (Fig 2A). The majority of these plaques were small at both timepoints, with a significantly higher increase in plaques with a volume above 100 µm^3^ at 20 months of age (Fig 2A). nEVs increased significantly from 3 to 20 months of age (Fig 2A). In addition, the number of nEVs associated with Aβ plaques significantly increased at 20 months of age (Suppl. Fig. 1B).

**Figure 2.**
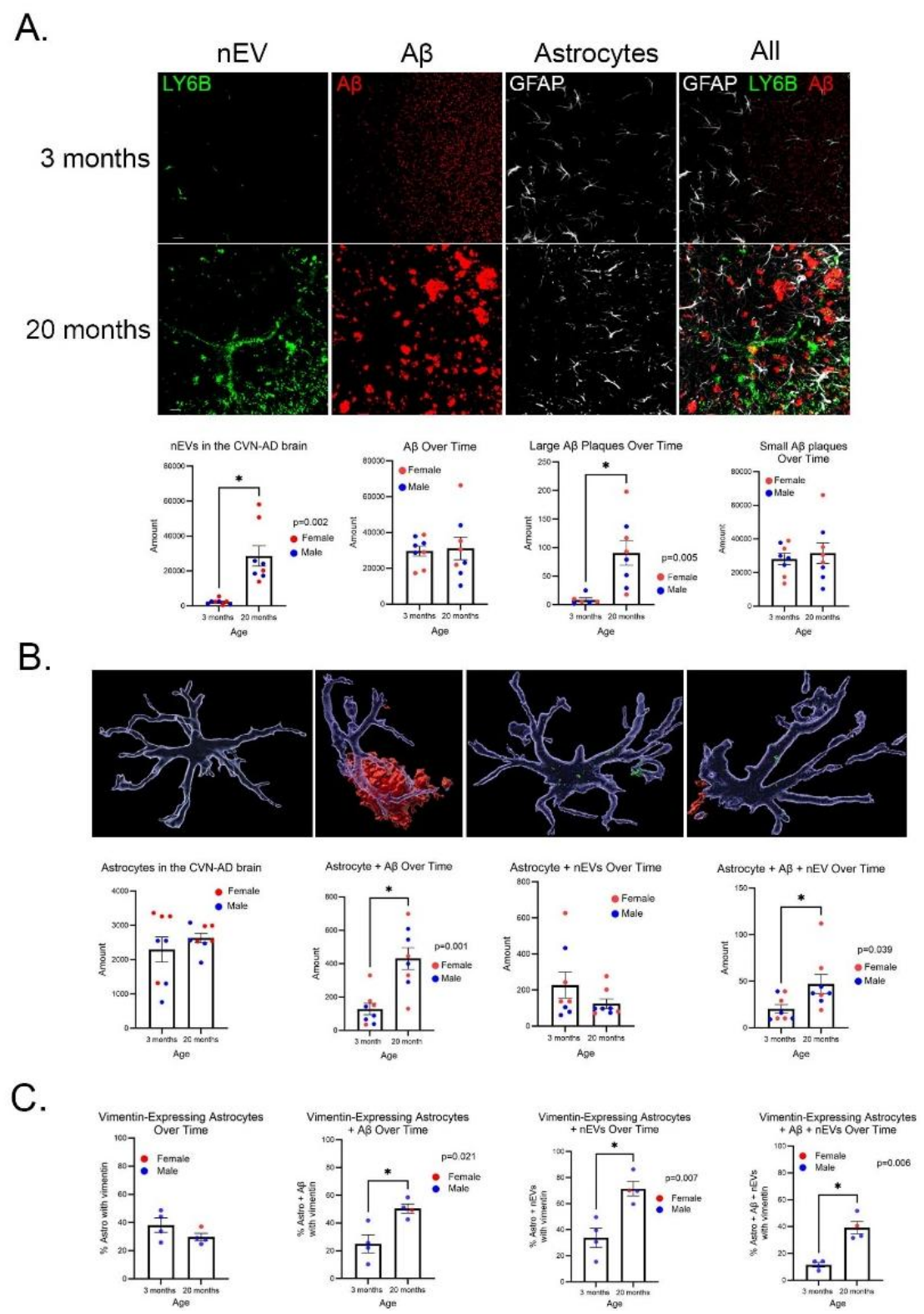
Characterization of astrocytes, nEVs, and AB in the CVN brain overtime. **A.** representative confocal images of nEVs, Aβ, and astrocytes in the orbital, subiculum, CA3, and thalamus regions of the brain. The amount of nEVs increases over time. Graphic representation of the number of Aβ and nEVs in the brain of CVN mice (4 regions combined). Small plaques were characterized plaques with values below 100 µm^3^, and large plaques were above 100 µm^3^. Scale = 10um. **B**. Representative 3D IMARIS reconstructions of astrocytes in the CVN brain. Graphs represent the overall number of astrocytes and those with internalized nEVs and / or Aβ over time. Scale = 5 um. **C**. Quantification of the proportion of astrocytes within each subtype expressing vimentin. *p<0.05. Red dots represent data from female mice; blue dots represent data from male mice.

### The number of astrocytes interacting with nEVs and Aβ changes with age

Astrocytes are important immune cells in the brain with activity implicated in AD etiology.^23^ Overall, the number of astrocytes observed using glial fibrillary acidic protein (GFAP) expression in the CVN brain remained constant with age (Fig 2B).

Characterization of astrocytes in the CVN brain showed four subtypes: astrocytes with no detectable inclusions, astrocytes with internalized Aβ, astrocytes with internalized nEVs, and astrocytes with internalized Aβ and nEVs (Fig 2B). The percentage of astrocytes with internalized proteins increased over time with 15% at 3 months and about 30% in 20 months. (Supp. Fig 1C). These subtypes were found in all brain regions analyzed. The number of astrocytes with Aβ, and astrocytes with Aβ and nEVs increased from 3-20 months of age. In the adult brain, vimentin has been proposed as a marker of both reactive astrocytes and disease-related astrocytic phenotypes. Our characterization shows that the percentage of astrocytes (without internalized proteins) expressing vimentin remains the same overtime (Fig 2C). The percentage of other astrocyte subtypes with vimentin increased significantly from 3 to 20 months of age (Fig. 2C).

### Astrocytes with internalized proteins show dynamic change in morphology over time

Morphological changes in astrocyte have been used reliability to characterize structural, and at times functional, changes in health and disease state.^18^ Previous studies defined reactive astrocytes to have shorter branches and thicker processes.^16^ Morphological complexity can also be assessed using the sum of intersections, maximum radius, Schoenen Ramification Index (SRI), and density index for each cell subtype. For comparison, these morphological characteristics were also assessed in WT astrocytes and those values used as baseline. Of note, all morphological characterization of astrocytes was performed on cells in the CA3 region of the hippocampus.

Overall, the complexity of astrocytes changed from 3 to 20 months of age in all subtypes except for astrocytes without internalized proteins (Fig 3A&B). In 20-month CVN mice, astrocytes with internalized nEVs, Aβ, nEVs+Aβ show significantly more branch intersections than those from 3-month-old CVN mice (Fig 3B). The sum of intersections was significantly decreased in astrocytes without internalized proteins from 3-months CVN mice when compared to WT (Fig 3C), suggesting a more reactive phenotype. The sum of intersection was significantly lower in all astrocyte subtypes from 3-month CVN mice when compared to 20-month mice (Fig 3c & Suppl. Fig 2A). Interestingly, the sum of intersections in all subtypes in 20 months CVN mice was comparable to the sum of intersections in astrocytes from WT control mice (Fig. 3C & Suppl. Fig 2A). At 20-months, the sum of interactions is significantly higher in astrocytes with nEVs +Aβ than those with no internalized proteins (Suppl. Fig. 2A).

**Figure 3.**
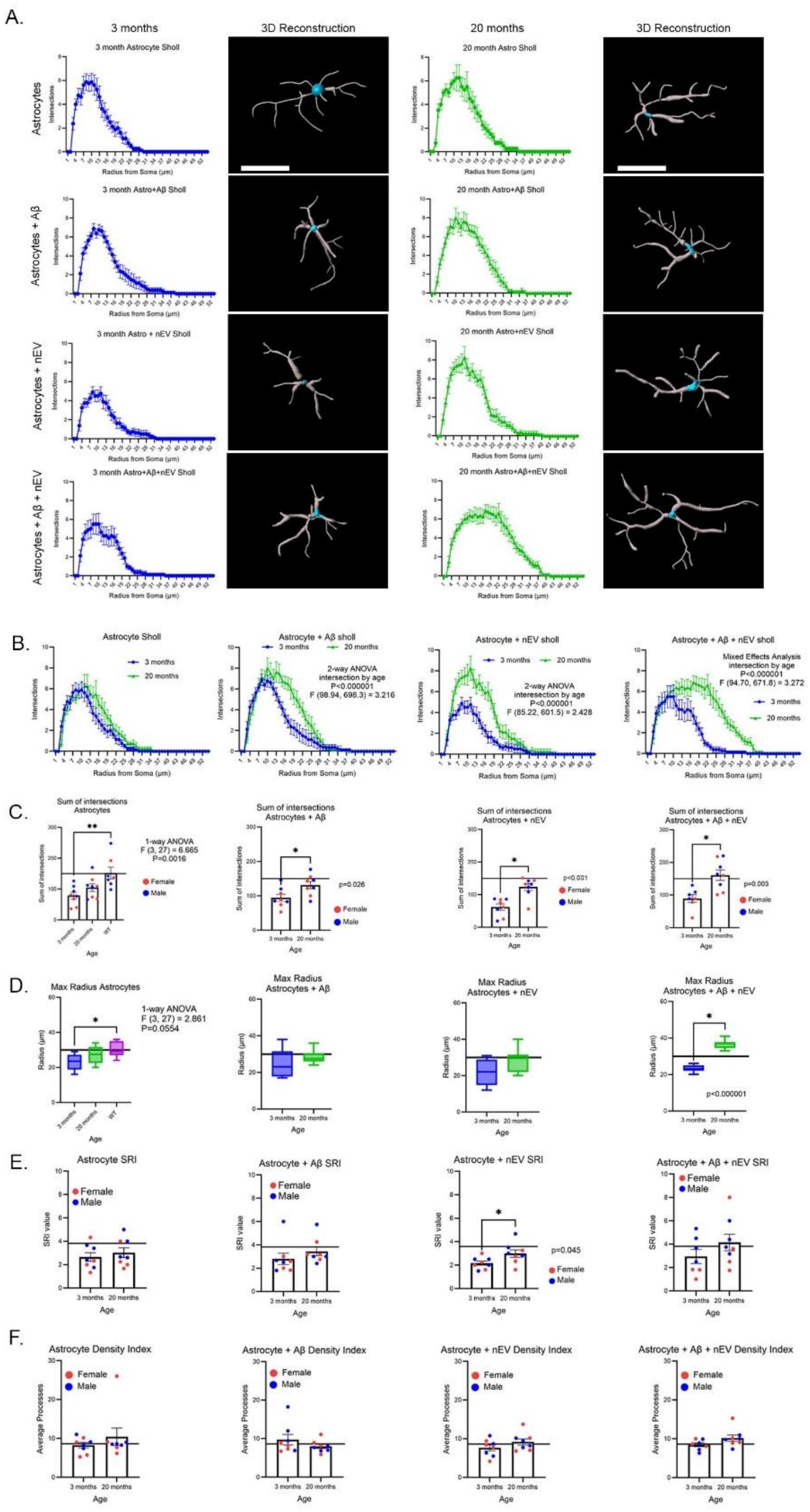
Morphological characterization of astrocytes in the CVN brain. **A.**Representative images and process distribution of select astrocytes in the CA3 region of the hippocampus of 3-month-old (n=8) and 20 months old (n=8) CVN mice. **B**. Overlay of process distribution (Sholl analysis) of astrocyte subtypes over time. **C**. The sum of interactions (SOI) was significantly different in astrocyte subtypes between the 3 months and WT (n=7), and 3 and 20 months of age. The black line represents the WT average SOI value at 152 interactions. **D**. Max radius of astrocytes changed significantly between the 3 months CVN mouse and WT mouse. It was also significantly different in astrocytes with Aβ and nEVs over time. The black line represents the average WT max radius, 30.71 µm. **E**. Schoenen ramification index (SRI) increased from 3 months to 20 months. **F**. There was no significant change in the density index over time. The red dots represent female values while the blue dots represent the male values. *p<0.05. Scale= 20um.

Similar to the sum of intersections, the maximum radius of astrocytes without internalized proteins was significantly lower in 3 months CVN mice when compared to WT (Fig. 3D). Astrocytes with Aβ or nEVs had a similar maximum radius between 3-months and 20-months CVN mice (Fig. 3D), which fell within range of control astrocytes from WT mice. Astrocytes with Aβ+nEVs had a higher maximum radius in the 20-month CVN mouse when compared to astrocytes in 3-month CVN mice (Fig. 3D). Similar to the sum of intersections, in 20-month-old CVN mice, astrocytes with Aβ+nEVs showed a higher maximum radius than those with no internalized proteins (Suppl. Fig. 2B).

There were no differences in SRI values across groups (Fig. 3E), except for astrocytes with nEVs at 20-months of age. Within age groups, there was no change in SRI value across subtypes (Suppl. Fig. 2C). Finally, there was no difference in the density index between astrocytes subtypes within and across age groups (Fig. 3F and Suppl. Fig. 2D).

## Discussion

This project shows the presence of nEVs in the brain of the CVN mouse model of amyloidosis. Our data shows that although the number of astrocytes with internalized proteins increased from 3 to 20 months of age, it makes up only a fraction of astrocytes. Our results also show that internalization of nEVs and/or Aβ is associated with changes in astrocyte morphology. The increase in vimentin expression in astrocytes with internalized proteins indicates a shift toward reactivity underlining a potential increase in astrocytic immune activity.

Our results show that both 3 and 20 months, the internalization of nEVs does not directly associate with changes to astrocyte morphology. Interestingly, internalization of both Aβ and nEVs associated with higher complexity in astrocyte morphology, including longer processes (as denoted by the max radius and sum of intersections), suggesting a potential shift in cellular function. This shift in morphology is most striking at 20 months, suggesting a potential dampening of reactivity into a new steady state phenotype. nEVs contain cargo that are pro- or anti-inflammatory.^24^ Characterization of nEV cargo at various disease stages could provide important information on molecules that may modulate astrocytic function during AD progression.

Finally, astrocytes readily phagocytose Aβ from the brain over the course of AD.^25^ Because they are not professional phagocytes, astrocytes degradation of Aβ plaques is slow.^25^ This leads to intracellular buildup of Aβ leading to astrocytic release of pro-inflammatory cytokines and increased cell reactivity.^25^ Our data show that the proportion of astrocytes with internalized Aβ with or without nEVs increase significantly over time. It is possible that the slow degradation of Aβ in astrocytes contributed to the accumulation of these cells overtime, leading to a significant increase in the population at 20 months of age. Overall, these data provide evidence that nEVs could be modulators of astrocytic function over the course of AD. More studies need to however be conducted to understand the extent of this modulation.

## Conclusion

Neutrophils are known to play a key role in neuroinflammation during AD. The CVN-AD mouse model lacks the typical neutrophils seen in mouse brains. When stained with LY6B antibodies, remnants with volumes less than 3 um^3^ can be observed. These remnants are nEVs which contain bioactive contents contain pro- and anti-inflammatory materials. nEVs can also have effects of immunosuppressing other immune cells, and as astrocytes are considered “immune” cells in times of neurodegenerative diseases, this would greatly affect astrocyte morphology during AD. As astrocytes internalize nEVs, they take on a more reactive phenotype.

Our results show that the number of nEVs over time increases significantly. However, the amount of AB plaques and small AB plaques stay consistent over time while a significant increase in large AB plaques can be observed at 20 months. This coincides with the increase of AB internalized by astrocytes at 20 months of age. Vimentin is also present in astrocytes with internalized proteins with a significant increase at 20 months of age, signifying a more reactive phenotype within the astrocytes. Further studies would need to be conducted to assess astrocytes in vitro with and without nEVs and their effects.

Our results also show that when astrocytes are internalized with nEVs and/or AB, their morphological state changes. The complexity of their branching and size can all be observed in both quantitively analysis and physical analysis on IMARIS. Astrocytes with internalized proteins have significantly higher interactions at 20 months than at 3 months, which also aligns with the maximum radial distance from their somas. This could suggest a potential shift in the overall size and function of the astrocytes.

One limitation of this project is the observational nature of it. Our data does not show the presence or internalization of nEVs to cause the changes observed in astrocyte morphology. In addition, this study does not evaluate the contents of nEVs at 3 and 20 months. Despite these limitations, these findings provide an initial characterization of nEVs and the observed morphological changes in astrocytes that interact with them in the presence of Aβ, providing further data in the role neutrophils may play in this disease progression.

## Acknowledgments

This project is the culmination of an undergraduate thesis project. As such, we would like to thank Drs Grace Savoy-Burke and Dr Susan Raylman for their feedback on the project. The project was partially funded by the NINDS award 1K22NS114363 awarded to Dr. Coulibaly. We would like to thank the West Virginia University Microscopy Core for the training and guidance for the use of the confocal microscope, which is supported by the US National Institutes of Health (NIH) (grants U54GM104942 and P20GM103434). We would also like to thank Ms. Cyrena King for her training on the using of the IMARIS software.

## Supplemental material

**Supplementary Figure 1.**
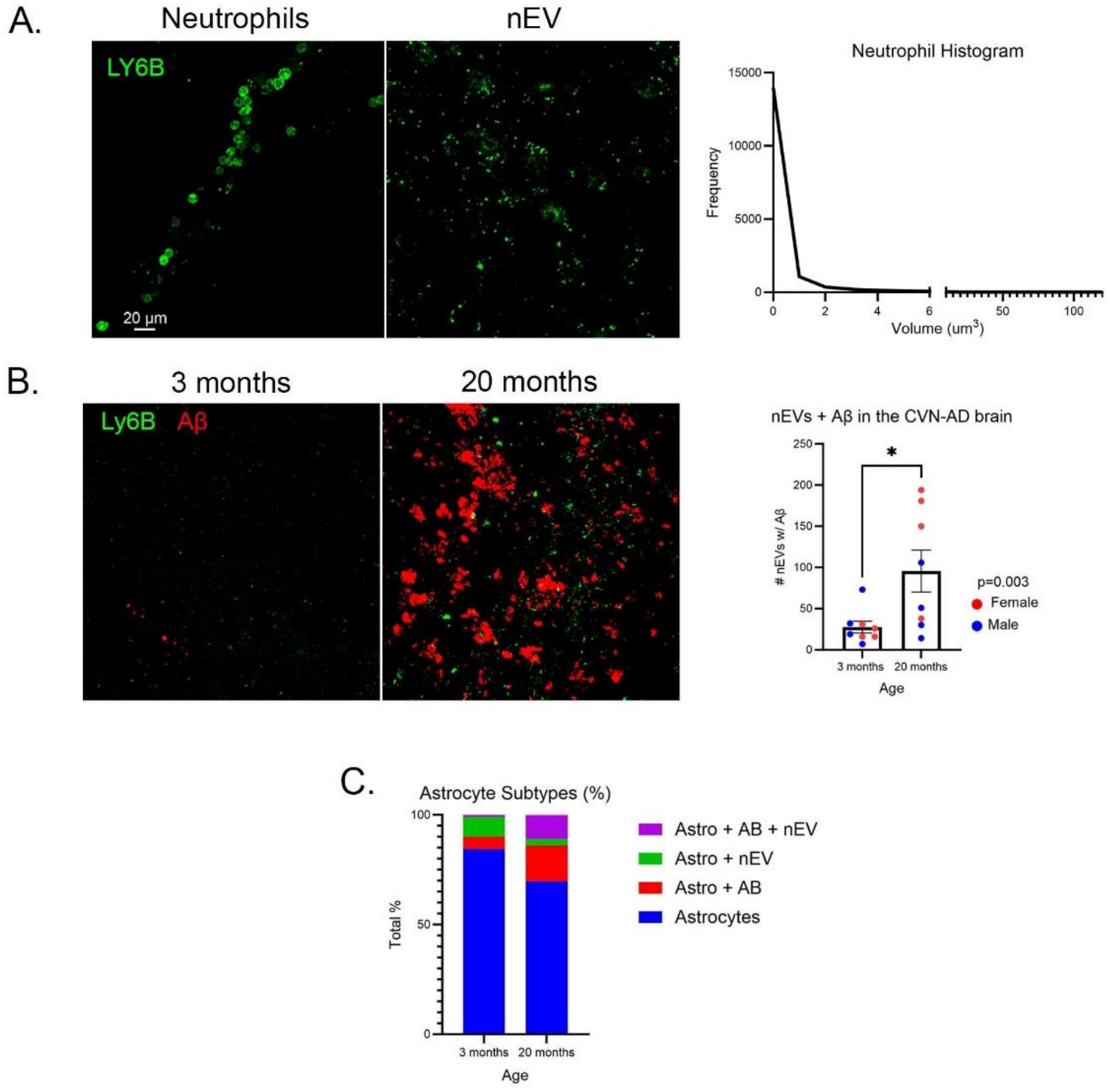
Neutrophils and Astrocytes. **A**. A comparison of LY6B+ staining in the parenchyma and in the CVN brain. A representative histogram binning LY6B positive surfaces with volumes between 0-120um^3 with the majority of LY6B+ volumes between 0-3um^3. **B**. nEV and AB interactions significantly increase overtime. Red dots represent data from female mice; blue dots represent data from male mice. **C**. Percentage breakdown of astrocyte subtypes within all four regions of the CVN brain. *p<0.05. Scale = 20 um.

**Supplementary figure 2.**
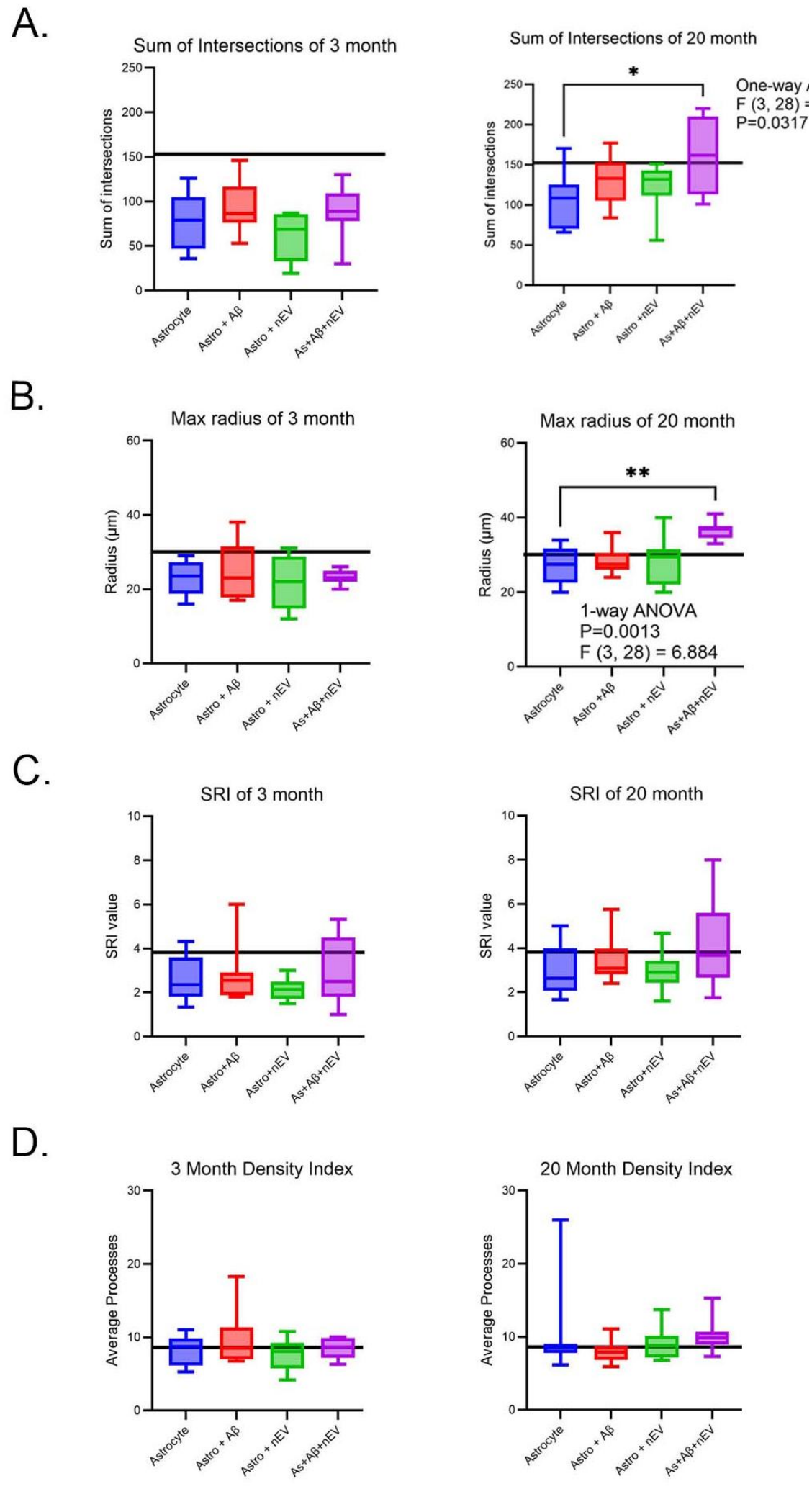
Astrocytic analysis within age. **A**. The sum of interactions (SOI) of astrocyte type within age. The black line represents the average SOI value of 152 interactions. **B**. Max radius of astrocyte type within 3- or 20-months of age. A difference was found between the max radius of astrocytes and astrocytes that internalized Aβ and nEVs in 20 months. The black line represents the average max density of WT values at 30.71 um. **C**. No changes were observed in the SRI values of astrocyte type within age. The black line represents the average WT SRI value at 3.82. **D**. No change was observed in the density index of astrocyte type within age. Black line represents the average density index of WT mice with a value of 8.6 average processes per astrocyte. *p<0.05.

